# From early warning signals to actionable prediction: forecasting hibernation onset in individual hamsters

**DOI:** 10.64898/2026.11.29.769939

**Authors:** Dongju Lim, Dasom Lee, Shingo Gibo, Boseung Choi, Jae Kyoung Kim

## Abstract

During seasons of cold and food scarcity, animals enter hibernation, profoundly reducing their metabolic rate and body temperature. Before hibernation, animals undergo extensive physiological remodeling, the mechanisms of which remain poorly understood. Studying this remodeling requires experiments on animals shortly before hibernation onset and, therefore, the ability to predict when each animal will begin hibernating. This is challenging, however, because the timing of onset varies widely among individuals. This motivated extensive investigation of early warning signals (EWS) for hibernation; yet, most studies have not used them to predict onset prospectively in individual animals, and the existing prediction method relies on a moving-average criterion that is highly sensitive to noise in body-temperature data. In this study, we developed a predictability-based framework for forecasting hibernation onset from noisy body-temperature data. Using an echo state network, the framework tracks the loss of predictability associated with an approaching critical transition and incorporates individualized calibration and an elapsed-time trend. When applied to body-temperature data from 10 Syrian hamsters, our method predicted hibernation onset within 14 days in 60% of the animals. With the same setting, our method achieved a success rate of 53.8% in an independent cohort of 13 hamsters whose body temperature was sampled ninefold less frequently, whereas the conventional moving-average criterion failed in all cases. Moreover, whereas conventional EWS indicators signaled onset only a few hours in advance, our method provided warnings about a week ahead. Our framework enables hamsters approaching hibernation to be identified prospectively from body-temperature recordings alone, thereby facilitating studies of pre-hibernation physiology.

**Author Summary:** Many animals prepare for hibernation through physiological changes that begin days or weeks before body temperature falls dramatically. To study these changes, researchers need to know which animals are truly approaching hibernation, but Syrian hamsters vary widely in when they enter this state even under the same environmental conditions. We developed a computational method that uses each animal’s body-temperature record to identify when its temperature pattern becomes harder to predict, a sign that hibernation may be approaching. We adjusted the method for noisy measurements and individual differences and combined this signal with the time elapsed after exposure to short-day and cold conditions. In an initial group of 10 hamsters, our method predicted hibernation within 14 days in 60% of animals. Using the same overall prediction settings, it achieved 53.8% success in an independent group of 13 hamsters recorded much less frequently, while the conventional temperature-drop method failed in all 13. Importantly, our method typically provided several days of warning, whereas conventional early-warning measures often signaled only a few hours before hibernation. We expect this approach to make experiments on pre-hibernation physiology easier to plan and more efficient.

## Introduction

Hibernation is a survival strategy that enables animals to endure cold conditions and food scarcity (1–3), by profoundly reducing their metabolic rate and body temperature (4–6). A representative example is the Syrian golden hamster (*Mesocricetus auratus*), which enters hibernation after prolonged exposure to short-photoperiod and cold (SP-cold) conditions (7–11). During the pre-hibernation period preceding hibernation onset, hamsters undergo extensive physiological changes (7, 12, 13). For example, the body-temperature set point and body mass gradually decrease, and only individuals whose body mass falls below a certain threshold enter hibernation (7). In inguinal white adipose tissue, adipocytes shrink, beige adipocytes emerge, and the expression of genes involved in lipid metabolism increases before hibernation onset (12). Investigating these changes in greater detail requires identifying hamsters shortly before they enter hibernation and conducting experiments on these hamsters. However, the timing of hibernation onset varies substantially among individuals even under identical environmental conditions, making it difficult to identify hamsters approaching hibernation based solely on the time elapsed since SP-cold exposure (7, 14). This inter-individual variability has been recognized as a major confounding factor in studies of the pre-hibernation period (14). Therefore, predicting hibernation onset in individual hamsters in advance is crucial for elucidating the physiological mechanisms underlying hibernation and, ultimately, for facilitating the translation of its principles to medical applications (15–17).

To address this challenge, previous studies have investigated early warning signals (EWS) preceding hibernation. These studies have regarded hibernation as a critical transition associated with a bifurcation in the hamster thermoregulatory system and have sought indicators that signal the approach of this transition (18–20). One study showed that flickering in body temperature increases before the transition to hibernation (21). More recently, a study of Syrian hamsters showed that the variance, autocorrelation, and a power-spectrum-based indicator of body temperature increase as hibernation approaches and can distinguish the period immediately preceding hibernation from an earlier, stable period (14). These studies primarily established the existence of EWS before hibernation by demonstrating systematic changes in these indicators near hibernation onset. However, they did not provide individual-specific predictions of hibernation onset or evaluate how closely such predictions corresponded to the actual onset time.

An exception is the method proposed by Arai et al., which identifies the first time point at which the 24-h moving average of body temperature falls by at least 0.4 °C relative to its maximum over the preceding 2 days as a sign of imminent hibernation (22). However, the moving average of body temperature can also decrease because of fluctuations unrelated to hibernation—for example, when a hamster becomes wet because of a leaking water bottle. Consequently, this criterion can generate premature alarms or fail to detect hibernation shortly before its actual onset, limiting its predictive accuracy. Thus, existing approaches remain insufficient for reliably identifying individual hamsters that are approaching hibernation in time for prospective experiments.

To overcome these limitations, we adapted a machine learning–based method (23), namely predictability, which is based on the principle that the future state of a dynamical system becomes increasingly difficult to predict as the system approaches a critical transition. We modified the framework to operate robustly on noisy real-world body-temperature data and to accommodate individual differences in temperature dynamics, and applied it to body-temperature recordings collected every 10 min from 10 hamsters. For each hamster, we defined the predicted hibernation onset as the first time point at which the predictability-based measure crossed a predefined cutoff, thereby obtaining an individual-specific prediction time. Across a broad range of cutoffs, our method achieved higher prediction success rates than the conventional moving-average method, which achieved a success rate of 10%. Under the best-performing setting, our method predicted hibernation onset within 14 days in 6 of 10 hamsters (60%). Using same setting to an independent cohort of 13 hamsters, whose body temperature had been sampled more sparsely, achieved a success rate of 53.8%, whereas the conventional moving-average method achieved 0% on the same data. Together, these results demonstrate that our method predicts hibernation onset more accurately than the conventional approach and retains its predictive performance in an independent cohort with a different sampling interval. Ultimately, this framework may enable animals approaching hibernation to be identified prospectively from body-temperature recordings alone, thereby facilitating investigation of the physiological changes that occur during the pre-hibernation period.

## Results

### Hibernation onset is highly variable, and conventional prediction methods largely fail

Following exposure to SP-cold conditions, some Syrian hamsters eventually enter hibernation, whereas others do not hibernate within the observation period (8). Non-hibernating hamsters tended to maintain higher daily maximum body temperatures than hibernating hamsters (S1 Fig). Using the minimum of the 3-day moving average of daily maximum body temperature, a threshold of 36.8 °C correctly distinguished 13 of 17 hamsters (76%) as hibernating or non-hibernating (S1 Fig). However, this retrospective distinction does not indicate when an individual hamster will enter hibernation.

Even among hamsters that eventually hibernated, the timing of hibernation onset varied substantially across individuals. In the 10 hamsters analyzed here, the pre-hibernation period—from the start of SP-cold exposure to hibernation onset—ranged from 43 to 88 days (Fig. 1a, b). Thus, the time elapsed since SP-cold exposure alone is insufficient to identify when an individual animal is approaching hibernation. We therefore focused on predicting hibernation onset among hamsters that eventually entered hibernation.

**Figure 1.**
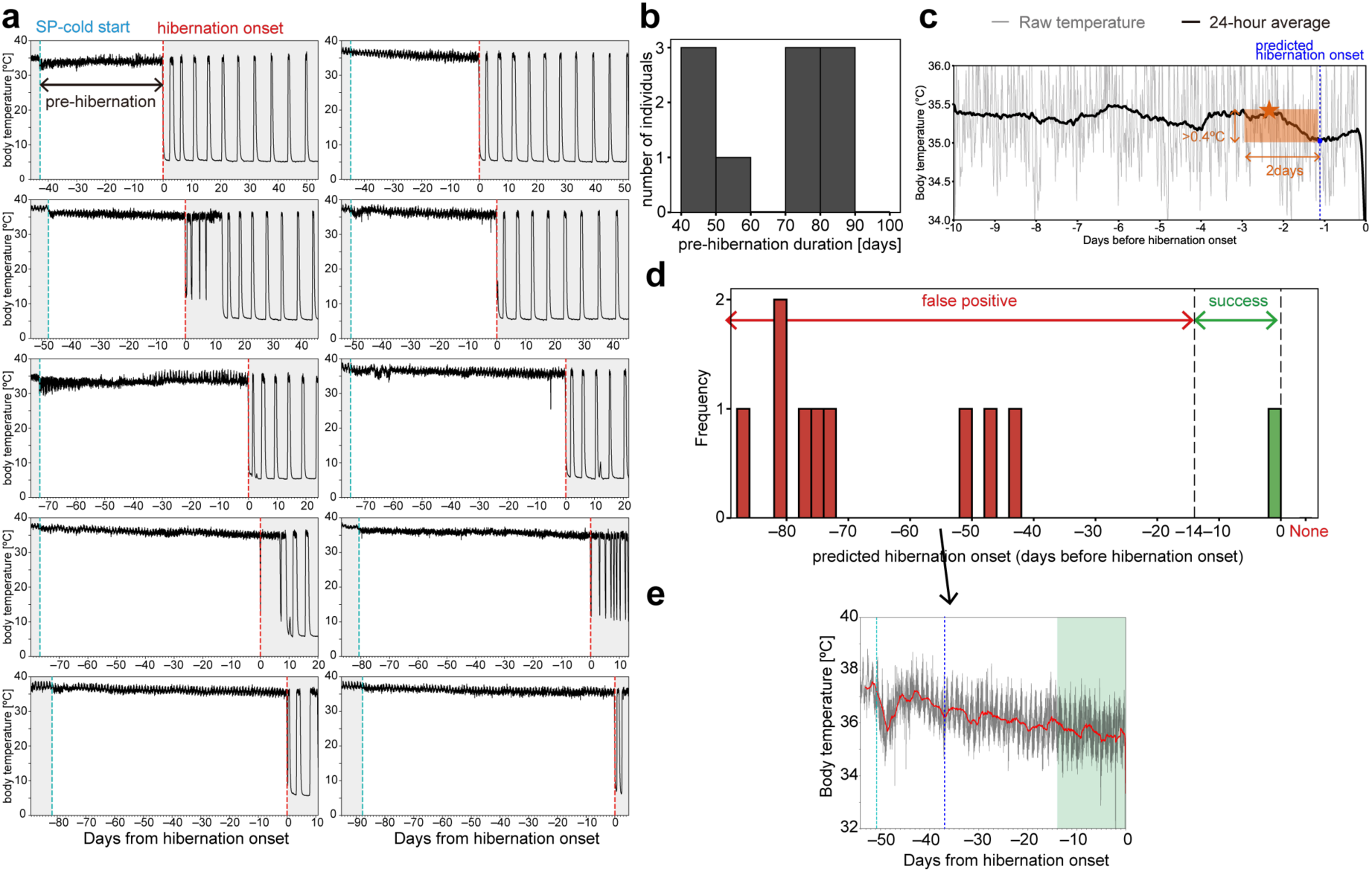
Variation in the pre-hibernation period length makes hibernation prediction challenging. **(a)** Body temperature profiles of 10 hamsters. The pre-hibernation period—defined as the interval from cold start (the time at which the photoperiod is set to 8L/16D and the ambient temperature is set to 4 °C; sky blue dashed line) to hibernation onset (the body temperature falls below 15 °C; red dashed line)—varies substantially across individuals. **(b)** Histogram of pre-hibernation period lengths across the 10 hamsters. The duration of pre-hibernation ranges from 43 to 88 days, making it challenging to predict the end of the pre-hibernation period (i.e., onset of hibernation). **(c)** Schematic illustration of the conventional method used to predict hibernation onset. This approach detects the first decrease of 0.4 °C in the 24-hour average body temperature (black line) relative to the maximum value (orange star) within the preceding 2-day window (orange box) and uses it to predict hibernation onset. **(d)** Histogram of the interval between predicted and true hibernation onset across 10 individuals. The temperature drop–based method predicted hibernation onset within 14 days (success) for only one hamster and frequently failed due to false positives (temperature drops occurring more than 14 days before the true hibernation onset). **(e)** Body temperature (gray) and its moving average (red) plot of a failure case (false positive).

A previously proposed temperature-drop method predicts hibernation onset from changes in the 24-h moving average of body temperature (Fig. 1c). Specifically, the first time point at which the 24-h moving average decreases by at least 0.4 °C relative to its maximum over the preceding 2 days is designated as the predicted onset.

When we applied this method to the 10 hamsters, hibernation onset was predicted within 14 days of the true onset in only 1 of 10 animals (10%; Fig. 1d). In the remaining nine hamsters, the criterion was reached more than 14 days before actual hibernation onset, resulting in premature predictions (Fig. 1d, e). These results show that the conventional temperature-drop criterion is highly susceptible to early false-positive predictions and motivate the development of a more robust method for forecasting hibernation onset.

### A modified predictability framework detects approaching bifurcation points

To address the limitations of the conventional approach, we adopted a predictability-based framework originally designed to detect bifurcation points in dynamical systems (Fig. 2a) (23). This method leverages the principle that as a system approaches a bifurcation, its future states become increasingly difficult to predict. By quantifying how accurately a given time window can be forecast, the approach enables the detection of an impending bifurcation.

**Figure 2.**
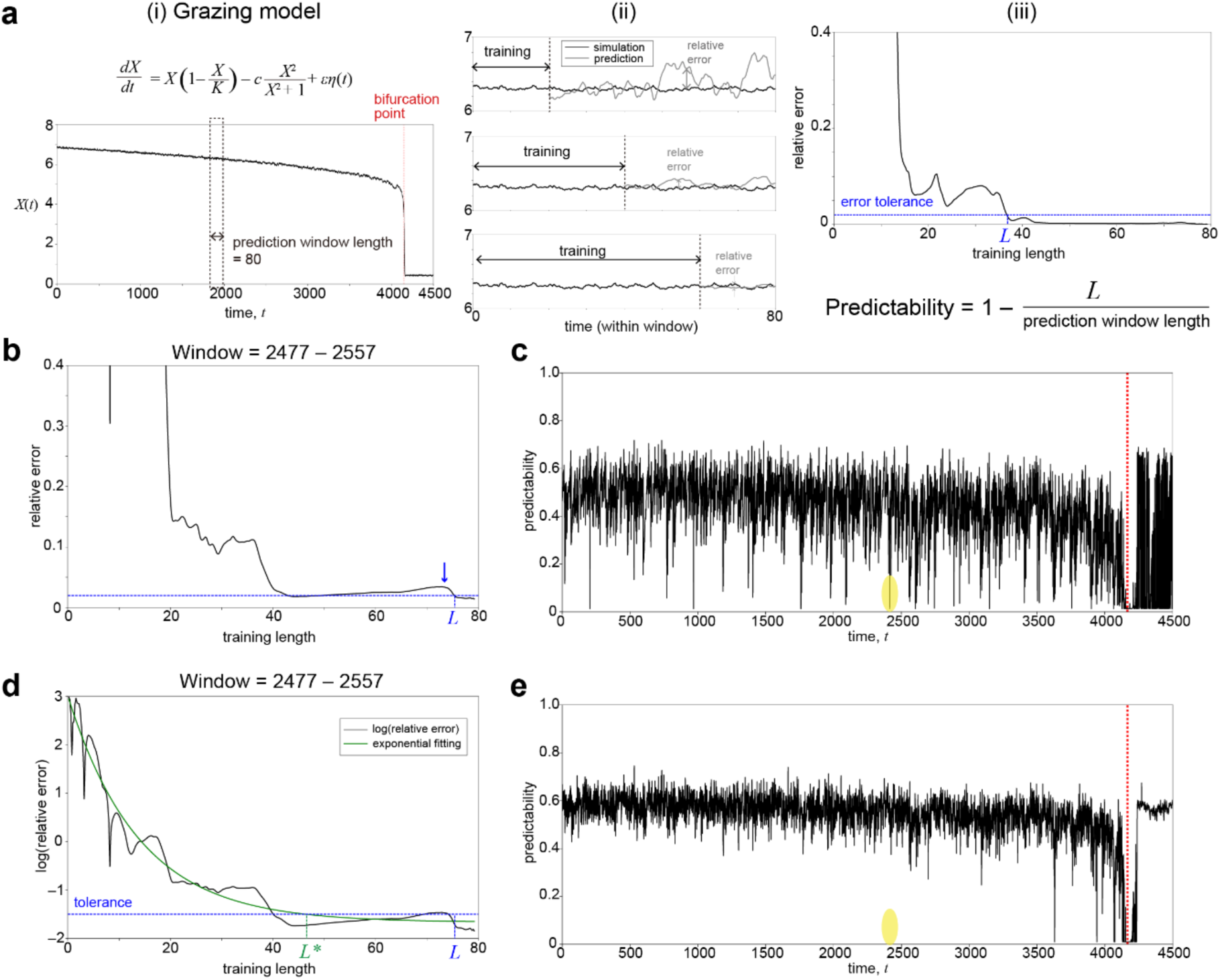
A new prediction method for detecting bifurcation points. **(a)** Schematic illustration of the predictability, the method for detecting bifurcation points. (i) Simulation of grazing model with noise (*η*), with parameters *K* = 10, *ε* = 0.02, and *c*(*t*) = 2.2 + 10^−4^*t*. Grazing model (i, top) shows an abrupt change near the bifurcation point (i, red dashed line). To detect this transition in advance, the predictability method evaluates how well future dynamics can be predicted from recent observations. For each time point, a prediction window of data (i, dotted box) is selected to compute predictability. For example, to calculate predictability at time = 2000s, data from time = 1920s to 2000 s are used. Within this window, the first portion of the data is used as a training set to train a machine-learning model (see Methods), and the remaining data are predicted to compute the relative error (ii; gray). As the size of the training set increases, the relative error is expected to gradually decrease (iii). From this, we calculate the minimum training size (*L*) for which the relative error remains below a predefined error tolerance (blue). Predictability is then defined as 1−*L*/(prediction window length). This formulation ensures that a lower predictability indicates a larger training size requirement for accurate prediction, suggesting that the system is closer to a bifurcation point. **(b)** Relative error as a function of training size for the prediction window spanning time = 2477–2557 s. Unlike the ideal case, a sudden surge in relative error (blue arrow) increases the required training size (*L*). **(c)** Predictability values calculated from the data in (a). A sudden surge in relative error observed in (b) led to a false-positive detection (yellow circle) of a bifurcation point (red) at time = 2557 s. **(d)** Log-relative error as a function of training size for the prediction window in (b) with exponential fitting. To mitigate the effect of sudden error spikes, an exponential model is fitted to the log-relative error (green curve) and used to estimate a corrected required training size, *L*\*. **(e)** Predictability values calculated after applying the log-exponential fitting to the data in (a). The correction using log-exponential fitting reduces false-positive detections.

In practice, for each time point, a data segment of a fixed length (e.g., data spanning 80s) preceding that point is extracted (Fig. 2a, (i), dotted box). The initial portion of this segment serves as the training set for a machine learning model (echo state network (ESN) in this study) (24), while the remaining portion constitutes the testing set on which the relative prediction error is computed (Fig. 2a, (ii)). As the training size increases, the relative error generally decreases (Fig. 2a, (iii)). We then calculate the minimum training size (*L*) at which the relative error is guaranteed to fall below a specified error tolerance (See Fig. 3 for more details how to determine the tolerance value). A larger *L* indicates that more data are needed to achieve the same prediction accuracy, implying that the system is becoming harder to predict. In light of this, predictability is defined as 1 − *L* / prediction window length (Fig. 2a, (iii), bottom).

**Figure 3.**
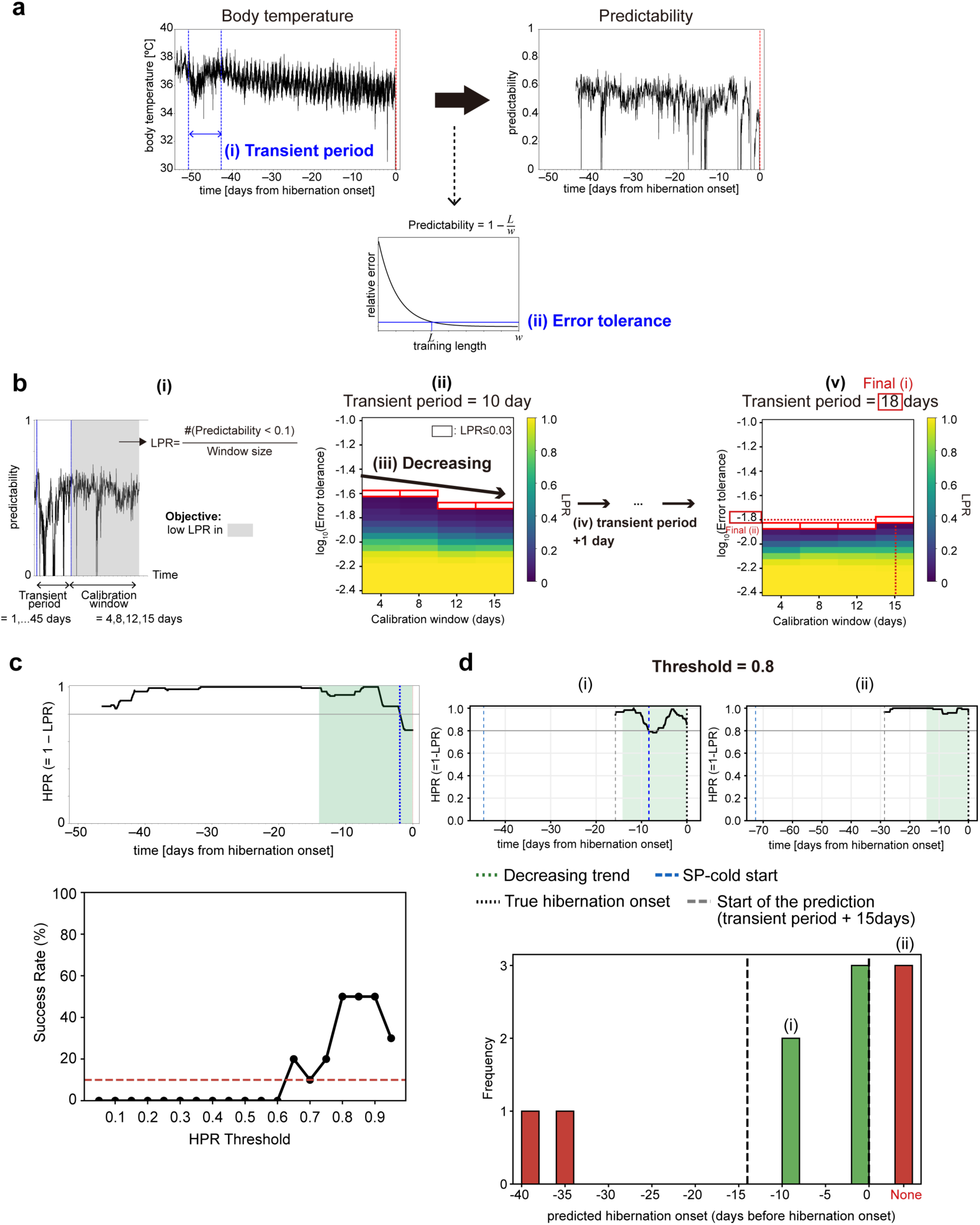
Predictability provides a more accurate prediction of hibernation onset compared to conventional methods. **(a)** Schematic illustration of the procedure for converting body temperature (left) into predictability values (right). First, we exclude the transient period (i), during which body temperature exhibits large fluctuations immediately after SP-cold start, regardless of hibernation. For the remaining data, predictability is computed using a predefined error tolerance (ii). This procedure involves two key hyperparameters: (i) transient period and (ii) error tolerance. **(b)** Schematic illustrating the procedure for determining hyperparameters using the earlier portion of the data, which are then used to predict hibernation onset in the later portion. We determine two hyperparameters by minimizing the low predictability rate (LPR), defined as the proportion of predictability values of 0.1 or smaller within a window (gray area) immediately following the transient period (i). We first compute LPR over a range of window sizes (4, 8, 12, 15 days) and error tolerances with the transient period ranging from 10 to 45 days (ii). For each window size, we identify the region yielding LPR ≤ 0.03 (white region in (ii)) and the minimum error tolerance at their boundary (required tolerance; red box in (ii)). If the required tolerance decreases as the window size increases, we extend the transient period by 1 day (iv) and repeat the procedure until the required tolerance no longer decreases with window size and increases for at least one window size (v). The first transient period satisfying this condition is selected as the final transient period (see Methods for more details), and the loosest tolerance at which LPR reaches 0.01 in the 15-day window is chosen as the final error tolerance. **(c)** (Top) Schematic illustration of hibernation onset prediction using predictability. With the hyperparameters determined in (b), we compute the high predictability ratio (HPR = 1 − LPR) and define the predicted hibernation onset (blue dotted line) as the first time point at which HPR falls below a threshold (gray line). (Bottom) Prediction success rate across different thresholds. The HPR-based method consistently outperforms the conventional approach (red dotted line), which yields success rate of 10% in Fig. 1d, over thresholds ranging from 0.75 to 0.95. **(d)** (Top) Two representative examples of HPR profiles showing successful (i) and failed (ii) predictions using a threshold of 0.8. (Bottom) Histogram of the interval between predicted and true hibernation onset across 10 individuals. Using an HPR threshold of 0.8 yielded a 50% success rate; 30% failed because HPR did not sufficiently decline, whereas 20% generated premature predictions more than 14 days before hibernation onset.

This framework assumes that the relative error decreases monotonically with increasing training size. However, in the presence of measurement noise, this assumption can be violated (Fig. 2b). When noise was added to simulation data from a grazing model, the relative error exhibited non-monotonic fluctuations, including abrupt increases at intermediate training sizes (Fig. 2b, blue arrow). Such spurious increases can lead to the selection of disproportionately large training sizes, resulting in anomalously low predictability values and, consequently, false positives—instances in which predictability drops despite no actual bifurcation being imminent (Fig. 2c).

To mitigate this issue, we introduced a log-exponential fitting procedure (Fig. 2d). Specifically, the logarithm of the relative error was computed, and an exponential function was fitted to this log-transformed curve to capture the overall decreasing trend while attenuating the influence of noise-induced fluctuations (Fig. 2d, green). When applied to the grazing model (25), this modification effectively prevented the selection of excessively large training sizes (Fig. 2e) and reduced the number of false positives from 44 to 1. With this improved predictability method in hand, we next applied it to detect the impending transition to hibernation from hamster body-temperature data.

### Individualized hyperparameter optimization improves hibernation prediction

Although the predictability framework can effectively detect approaching transitions, its baseline behavior differed substantially across individual hamsters. Therefore, we had to account for hamster-specific features before using predictability for hibernation prediction (Fig. 3a). In particular, immediately after the onset of SP-cold conditions, body temperature showed large transient fluctuations unrelated to impending hibernation (Fig. 3a (i)). Because these fluctuations produced spuriously low predictability, this early transient period needed to be excluded before predictability was evaluated over the subsequent period using an appropriate error tolerance (Fig. 3a (ii)).

To determine the appropriate length of the transient period, we considered candidate transient periods ranging from 10 to 45 days (Fig. 3b (i)). For each candidate transient period, we defined calibration windows of 4, 8, 12, and 15 days immediately following the transient period (gray window in Fig. 3b (i)). Within each calibration window, we calculated the low predictability rate (LPR), defined as the fraction of predictability values below or equal to 0.1, across error tolerances ranging from 10^-2.4^ to 10^-1^ (see Methods for details). We then summarized the LPR values for different combinations of calibration-window length and error tolerance as a heatmap (Fig. 3b (ii)).

In each heatmap, we focused on the region in which LPR was ≤ 0.03 (white region in Fig. 3b (ii)), indicating that low-predictability events were sufficiently rare within the calibration window, as intended. However, a low LPR alone does not necessarily indicate that the initial transient fluctuations have been fully excluded. For example, if the boundary of the low-LPR region shifted toward smaller error tolerances as the calibration window became longer (i.e., the boundary is decreasing; red boxes in Fig. 3b (ii)), even a stricter error tolerance was sufficient to maintain LPR ≤ 0.03 in the longer window. This behavior indicates that low-predictability events were concentrated near the beginning of the calibration window and became diluted as more stable data were included, suggesting that residual transient fluctuations remained in the early part of the window. We therefore progressively increased the candidate transient period until the required error tolerance no longer decreased with increasing calibration-window length and increased for at least one window length (Fig. 3b (iv)). The first transient period satisfying this criterion was selected as the individualized transient period (see Methods for details; Fig. 3b (v)), and the loosest error tolerance at which the LPR reached 0.01 in the 15-day calibration window was selected as the final error tolerance.

Using these individually calibrated parameters (transient period and error tolerance), we calculated predictability throughout the remaining pre-hibernation period. Because individual predictability values were noisy, we summarized them as the high-predictability ratio (HPR), defined as the fraction of time points with predictability greater than 0.1 within a 5-day moving window (Fig. 3c, top). HPR therefore equals 1 − LPR computed over that moving window, and a decline in HPR indicates that low-predictability events are becoming frequent. The first time point at which HPR fell below a specified threshold was defined as the predicted hibernation onset, and a prediction was considered successful if it occurred within 14 days before the true hibernation onset.

We evaluated this procedure for HPR thresholds from 0.05 to 0.95 (Fig. 3c, bottom). For thresholds of 0.75-0.95, the success rate was 20–50%, exceeding the 10% achieved by the conventional temperature-drop method (Fig. 1d). At the best-performing HPR threshold of 0.80, hibernation was successfully predicted in 5 out of 10 hamsters (Fig. 3d (i)). Among the remaining hamsters, three showed no sufficient decline in HPR (Fig. 3d (ii)), whereas two crossed the threshold more than 14 days before hibernation onset, resulting in premature predictions.

### Incorporating an elapsed-time trend improves the robustness of hibernation prediction

The primary mode of failure in HPR-based prediction was that HPR did not decrease to the designated threshold in several hamsters (Fig. 3d (ii) and Fig. 4a, left). To address this limitation, we incorporated the biological expectation that the probability of hibernation increases with the elapsed time since SP-cold start. Specifically, we applied a linearly decreasing trend to HPR, generating a HPR with trending (HPR-T), and used the time point at which HPR-T fell below the threshold as the predicted hibernation onset (Fig. 4a, right).

**Figure 4.**
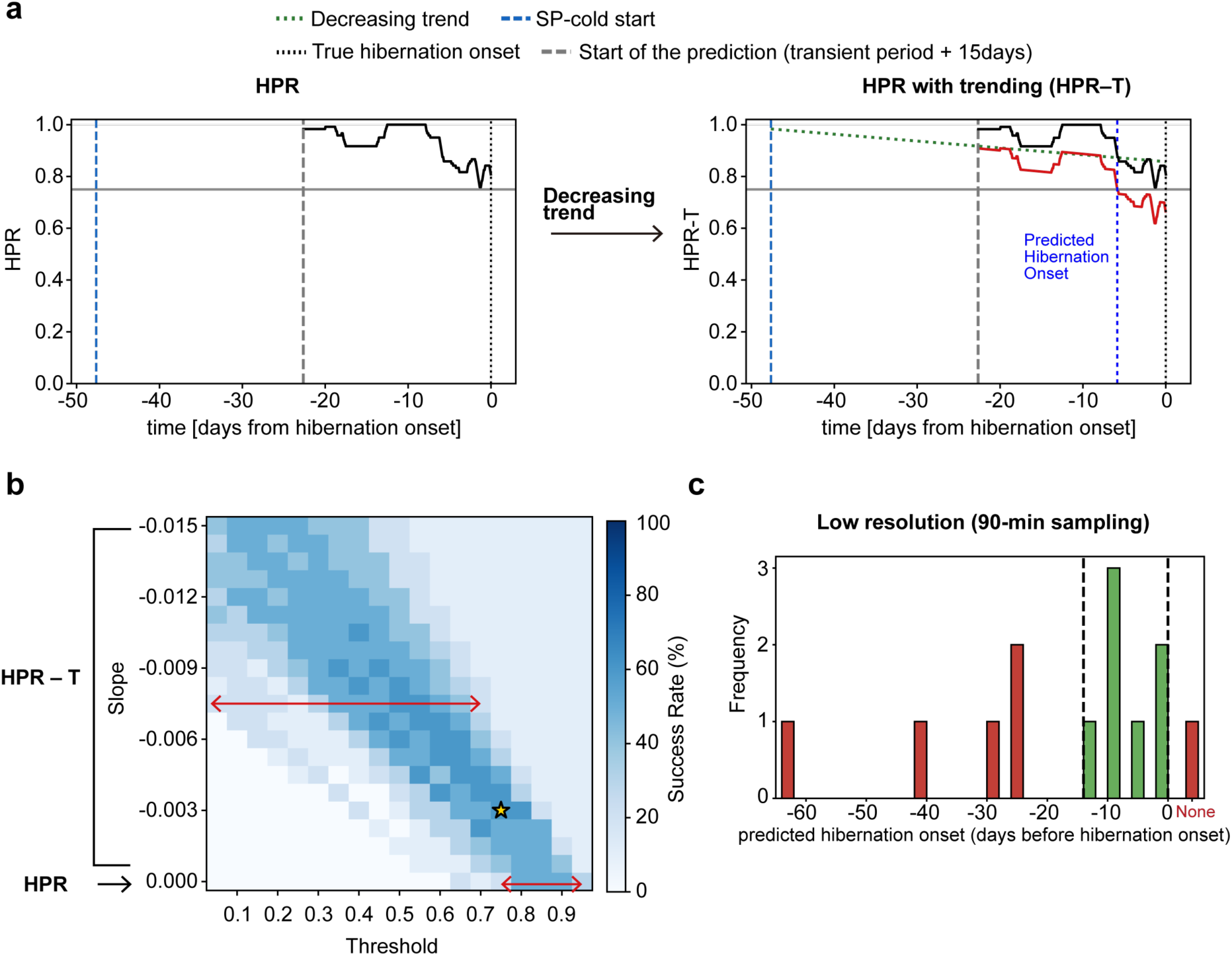
Incorporating a decreasing trend improves the robustness of hibernation prediction. **(a)** Schematic illustration of the procedure for incorporating a decreasing trend into the HPR values. To prevent prediction failures caused by insufficient reduction in HPR over time (left), we subtract a linear trend (green dotted line) representing the increasing baseline probability of entering hibernation as time progresses after the cold start (right). The HPR with trending (HPR-T; red) is then used to predict hibernation onset by identifying the first time point (blue dotted line) at which it falls below a predefined threshold (gray line). **(b)** Heatmap of prediction success rates across different combinations of the HPR threshold and the slope of the decreasing trend. Without incorporating the decreasing trend, the HPR-based method outperforms the conventional temperature-drop method over a relatively narrow threshold range of 0.75–0.95 (bottom red arrow). On the other hand, incorporating the decreasing trend (HPR-T) enables robustly high success rates across a much broader threshold range of 0.05– 0.7 (top red arrow). **(c)** Histogram of the interval between predicted and true hibernation onset across 13 hamsters with low sampling frequency (i.e., 90-min sampling) data. The prediction was made with the optimal slope and threshold for 10 high-sampling-frequency data (star in (b)). HPR-T achieved a success rate of 53.8% (7 out of 13), comparable to the 60.0% success rate in the high-sampling-frequency data.

We systematically varied both the slope of the decreasing trend and the threshold to evaluate prediction performance. Without the decreasing trend, the HPR-based method outperformed the conventional method over a threshold range of 0.75-0.95. In contrast, incorporating the decreasing trend (HPR-T) maintained high success rates across a much broader threshold range of 0.05-0.7 (Fig. 4b). These results demonstrate that incorporating the temporal trend into the predictability-based measure makes HPR-based prediction less sensitive to threshold choice, thereby improving its robustness. In particular, with the best-performing setting, a threshold of 0.75 and a slope of −0.003, HPR-T correctly predicted hibernation onset within 14 days in 6 of the 10 hamsters, a success rate of 60.0% (Fig. 4b).

To test whether this setting generalizes beyond the data used to select it, we applied HPR-T with the same threshold and slope to an independent cohort of 13 additional Syrian hamsters, whose body temperature was sampled nine times less frequently (every 90 min rather than every 10 min) (7, 9). Despite this substantially lower temporal resolution, HPR-T achieved a success rate of 53.8% (7 out of 13), comparable to the 60.0% success rate in the initial cohort (Fig. 4c; S2 Fig shows that this success rate is robust to the range of thresholds and slopes). In contrast, the conventional temperature-drop method did not correctly predict hibernation onset in any of the 13 animals (0%). These results indicate that HPR-T generalizes to an independent cohort and retains predictive performance despite a ninefold reduction in sampling frequency.

### HPR-T provides a longer lead time than conventional early warning signals

We achieved a higher success rate for predicting hibernation onset than the conventional method by identifying the first time point at which HPR-T fell below a cutoff (Fig. 4). To examine how much HPR-T, and the predictability on which it is based, contributed to this success, we replaced HPR with alternative measures and predicted hibernation onset following the same procedure as in Figs. 3 and 4 (Fig. 5).

**Figure 5.**
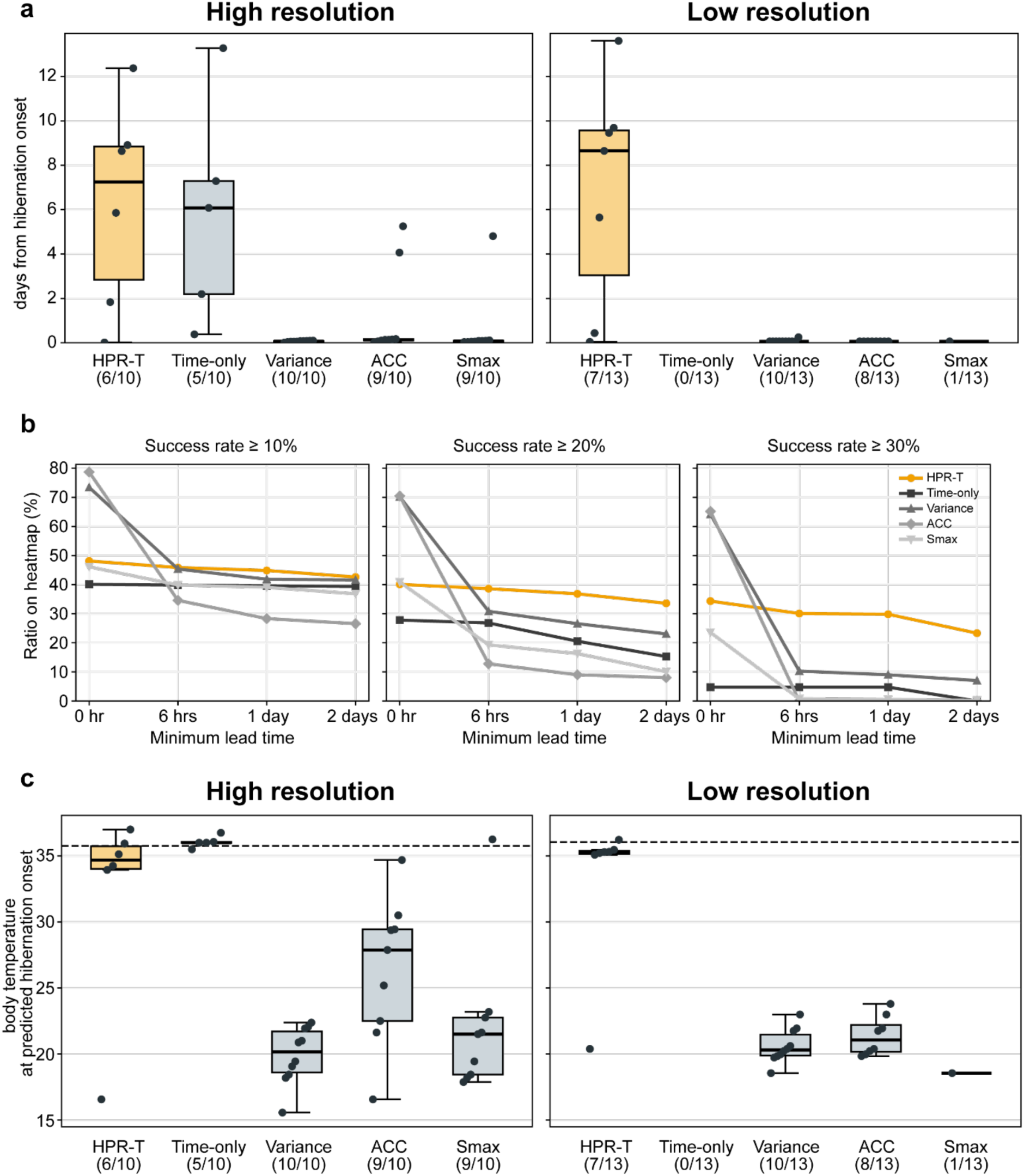
**Conventional EWS indicators detect, rather than anticipate, hibernation onset**. **(a)** Time between the predicted and true hibernation onset for HPR-T, variance, autocorrelation coefficient (ACC), the spectral density-based measure (Smax), and the time-only baseline in the high-resolution (left) and low-resolution (right) datasets. Only successful predictions are shown; numbers in parentheses indicate the number of successful predictions out of all hamsters. Predictions based on conventional EWS indicators were mostly made only 1.6– 3.2 h before hibernation onset. **(b)** Ratio of threshold–slope combinations (out of 399) yielding success rates above 10% (left), 20% (center), and 30% (right) when predictions made less than a given minimum lead time (0 h, 6 h, 1 d, or 2 d) before hibernation onset were counted as failures. Yellow, HPR-T; square, time-only baseline; triangle, variance; rhombus, autocorrelation; inverted triangle, Smax;. As the minimum lead time increased, the number of successful combinations decreased sharply, particularly at success-rate criteria of 20% and 30%, for the conventional EWS indicators, whereas it remained largely stable for HPR-T. **(c)** Body temperature at the predicted hibernation onset for the same cases as in (a). Dashed lines indicate the median body temperature during the pre-hibernation period. Conventional EWS indicators predicted hibernation onset when body temperature had already fallen well below this median, indicating that they detected the abrupt decrease in body temperature rather than anticipating it.

First, we replaced HPR with a constant value of 1 and determined hibernation onset solely based on slope and threshold, which is equivalent to predicting hibernation onset at a fixed time after SP-cold exposure based on elapsed time alone. Under its best-performing setting (slope and cutoff), this time-only baseline achieved lower success rates than HPR-T (50% and 0% in the initial and independent cohorts, respectively; Fig. 5a), indicating that HPR provides information beyond elapsed time. We then replaced HPR with the EWS indicators used in previous studies (14, 18, 19), namely variance, autocorrelation, and a spectral density-based measure (Smax). Under the best-performing setting for each indicator, these indicators achieved success rates of 8–100% under the 14-day criterion, with variance and autocorrelation even outperforming HPR-T (Fig. 5a).

However, most of these predictions using existing EWS indicators were made immediately before hibernation onset, with median lead times of only approximately 1.6–3.2 h (variance, 1.6 h; autocorrelation, 3.2 h; Smax, 2.0 h). In contrast, the median lead time of HPR-T was approximately 7– 9 days. Consistently, when predictions made less than 6 h, 1 day, or 2 days before hibernation onset were counted as failures, the number of threshold–slope combinations yielding success rates above 10– 30% decreased sharply for the conventional EWS indicators, whereas it remained largely stable for HPR-T up to a minimum lead time of 1 day (Fig. 5b). This indicates that the short lead times of the conventional EWS indicators are not specific to their best-performing settings.

These findings suggest that the three conventional EWS indicators (i.e., variance, autocorrelation, and Smax) mainly detected dynamical changes accompanying the rapid decline in body temperature, rather than anticipating the approaching transition. Indeed, the median body temperature at the predicted onset was approximately 35 °C for our method, close to the median during the pre-hibernation period (approximately 36 °C), whereas it had already dropped to approximately 19–28 °C for the conventional EWS indicators (Fig. 5c). Thus, the conventional EWS indicators detected the abrupt decline only after body temperature had already begun to fall.

## Discussion

Previous studies have identified early warning signals (EWS) that precede hibernation onset (14, 21), but methods for predicting when hibernation actually begins have remained limited to moving-average-based approaches with limited accuracy (22) (Fig. 1). To overcome this limitation, we applied a predictability-based method (Fig. 2); in particular, we introduced log-exponential fitting to reduce false positives in noisy data (Fig. 2) and calibrated the transient period and error tolerance for each hamster to account for inter-individual differences in body-temperature dynamics (Fig. 3). In the initial cohort of 10 hamsters, our method outperformed the conventional moving-average method (10% success rate) for HPR thresholds of 0.75-0.95 (Fig. 3), and HPR-T, which incorporates an elapsed-time trend, predicted hibernation onset within 14 days in 6 of 10 hamsters (60%) with a threshold of 0.75 and a slope of -0.003 (Fig. 4). When the same threshold and slope were applied without modification to an independent low-resolution cohort of 13 hamsters, HPR-T achieved a success rate of 53.8%, whereas the conventional moving-average method failed in all cases (0%). These results indicate that our method can be applied to a different cohort and to data with lower temporal resolution without retuning the global threshold and slope, suggesting its potential utility in experimental settings.

Beyond success rates, HPR-T and conventional EWS indicators differed markedly in when they predicted hibernation onset: whereas HPR-T provided warnings days in advance, the conventional indicators responded mainly to the abrupt decline in body temperature itself and thus signaled hibernation only hours before onset (Fig. 5). These last-minute predictions were counted as preceding hibernation onset, because hibernation onset was defined in this study as the time at which body temperature fell below 15 °C. However, such time points may already be too late for studying the physiological changes that occur immediately before hibernation. Pre-hibernation remodeling proceeds over several days to weeks before hibernation onset (7, 12), and many experiments, such as those requiring scheduled tissue sampling or drug administration, must be prepared in advance; a warning issued only a few hours beforehand leaves insufficient time to plan them. Moreover, at a 90-min sampling interval, a lead time of a few hours corresponds to only one or two measurements, leaving virtually no margin for action. Taken together, our method, which provides an actionable warning several days in advance, is better suited than conventional EWS indicators, which detect the transition only a few hours beforehand, for studying the state immediately preceding hibernation.

Our method predicts hibernation onset solely from body temperature. However, other physiological and behavioral variables also change during the pre-hibernation period. For example, the body mass of Syrian hamsters gradually decreases after exposure to SP-cold conditions (7), and in other hibernators, a spontaneous reduction in food intake, known as pre-hibernation satiety, has been reported several weeks before hibernation onset (26). Combining body temperature with such variables, including body mass and food intake, may therefore make the prediction more robust, for example by enabling prediction in hamsters whose temperature-based predictability signal was insufficient. Moreover, because the echo state network used to compute predictability can handle multivariate inputs, additional variables can be readily incorporated into the current framework. Validating the accuracy of such a multivariate extension is a promising direction for future work.

Our method also has the potential to reduce the number of animals used in hibernation research. By increasing the success rate of predicting hibernation onset within 14 days from 10% with the conventional moving-average method to 50–60%, it may reduce the number of hamsters that must be screened to obtain individuals in the state immediately preceding hibernation. This is consistent with the global effort to reduce animal experimentation. The 3Rs principle, which calls for the replacement, reduction, and refinement of animal experiments (27), is a legal requirement in the European Union under Directive 2010/63/EU (28). In 2025, the US National Institutes of Health also announced that it would require that animal studies use the minimum number of animals necessary for rigorous and reproducible results (29). In this context, a prospective study quantifying how much our algorithm actually reduces the number of animals required will be highly valuable.

Despite these advantages, several limitations need to be addressed to fully validate our method and enable its practical use. First, the sample size was small, comprising 10 hamsters with high-resolution data and 13 hamsters with low-resolution data, all from a single laboratory, and the estimated success rates are therefore subject to considerable uncertainty. Validation in larger cohorts and in data from independent laboratories is essential. Second, to account for individual characteristics, our method requires data from a certain period after the onset of SP-cold conditions, namely the transient period plus the 15-day calibration window (Fig. 3b). Hibernation prediction can therefore begin only after this initial observation period. Given that the transient period was searched up to 45 days and the calibration window was 15 days, this required period could exceed the pre-hibernation period in hamsters that enter hibernation early, although this did not occur in the present study (S3 Fig.). Developing methods that can estimate individual body-temperature characteristics from a shorter initial period would greatly enhance the practical applicability of our approach. Third, HPR-T applies the same linear elapsed-time trend to all hamsters (Fig. 4). Consequently, in hamsters with a particularly long pre-hibernation period, HPR-T may fall below the cutoff irrespective of the actual signal, resulting in false positives. This assumption could be relaxed by replacing the linear trend with, for example, a population-derived time-to-hibernation or survival model, and validating such an extension is a promising direction for future work.

## Methods

### Data description

We used previously published body-temperature data of Syrian hamsters from two cohorts. The first (high-resolution) cohort consisted of body-temperature recordings sampled every 10 min, reported by Nakagawa and Yamaguchi (8). The second (low-resolution) cohort consisted of 13 hamsters whose body temperature was sampled every 90 min, corresponding to datasets #1–#13 compiled by Gibo et al. (9) and originally reported by Chayama et al.(7). In both cohorts, body temperature was recorded after the hamsters were transferred to SP-cold conditions (8 h light/16 h dark, 4 °C), and hibernation onset was defined as the first time point at which body temperature fell below 15 °C (9). Hamsters that did not enter hibernation were excluded from the analysis. In addition, of the 12 hamsters in the high-resolution cohort that entered hibernation, 2 were excluded because their body temperature showed abnormally large fluctuations (variances of 1.357 and 1.368 °C² vs. 0.503 ± 0.121 °C², mean ± SD, in the other hamsters), leaving 10 hamsters for analysis.

### Conventional method of hibernation onset prediction

We implemented the conventional method for predicting hibernation onset in 10 hamsters (Fig. 1), following a previous study (22). Specifically, we computed the 24-hour moving average of body temperature and identified the first time point after the cold start at which this average decreased at least 0.4 °C relative to its maximum over the preceding two-day period (Fig. 1c). We considered a prediction successful if it was made within 14 days before hibernation onset, because physiological changes have been reported to emerge approximately 2 weeks before hibernation onset in Syrian hamsters (7, 22)

### Predictability calculations

To predict the onset date of hibernation, we utilized the predictability method (23). Predictability quantifies how much a certain window in the data is predictable. In particular, to calculate the predictability at each hourly time point, we extract the window preceding this time point with a predefined prediction window length. Within this window, the first n time points (n = 4, 5, …, 399) are used to train the ESN model and predict the rest of the window one step ahead with the trained ESN model (24, 30). The relative error of this prediction is calculated across different sizes of the training portion. Then we fit the following log-exponential model to the relative error:

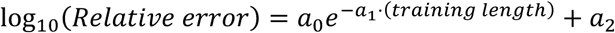

Then, the training size where the fitted log-exponential model goes below the tolerance is chosen to be the final training size, L. Predictability is then defined as:

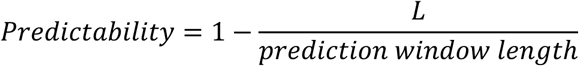

Here, the prediction window length was set to 80s for the grazing model (Fig. 2) and 2.8 days for hamster hibernation (Fig. 3, 4). The predictability was calculated every 0.2s for the grazing model and hourly for hamster hibernation. For both datasets, the ESN hyperparameters were set as follows: number of reservoir nodes=2000, leaking rate=0.1, spectral radius=0.95, sparsity=0.02, maximum absolute value of the input weights=0.085, and the regularization parameter for Ridge regression=10^-8^.

### Simulation of the grazing model

We illustrated the contribution of log-exponential fitting to the robustness of the predictability using the grazing model (Fig. 2). The grazing model is defined as follows:

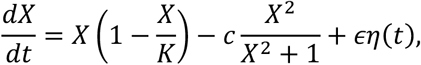

where *X*(*t*) denotes the biomass of the vegetation, *K* is the carrying capacity, *c* is the maximum grazing rate, *ε* is noise level, and *η*(*t*) represents Gaussian white noise. In Fig. 2a, the parameter values were set to *K* = 10 and *ε* = 0.02, and the simulation time step was set to Δ*t* = 0.2. To induce the bifurcation, the grazing rate was slowly increased over time according to *c*(*t*) = 2.2 + 10^−4^*t*.

### Determination of the transient period and hyperparameters

To accurately predict the onset of hibernation, we optimized (i) the transient period immediately after the short-photoperiod and cold (SP-cold) exposure and (ii) the error tolerance (Fig. 3). In particular, we sought a transient period and error tolerance combination that minimizes false positives (i.e., predictability ≤ 0.1) at the beginning of the pre-hibernation period.

We first set candidate transient periods to 10–45 days after the onset of the SP-cold condition, in 1-day increments. For each candidate transient period, calibration windows of 4, 8, 12, and 15 days were considered immediately after the transient period. Within the calibration window, predictability was calculated for tolerance values ranging from 10^−2.4^ to 10^−1.0^ in increments of 0.05 in log scale (Fig. 3b, (ii)). We then calculated the low predictability rate (LPR), defined as the frequency with which predictability was 0.1 or smaller :

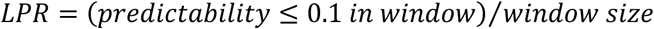

For each candidate transient period, a heatmap of LPR was constructed with the window size after the transient period on the horizontal axis and tolerance on the vertical axis (Fig. 3b). For each window size, we defined the required tolerance as the minimum tolerance satisfying LPR ≤ 0.03 (red boxes in Fig. 3b). If the transient period is too short and unstable dynamics remain in the subsequent window, predictability ≤ 0.1 tends to occur at the beginning of the window. In this case, relatively large tolerance values are required, and the required tolerance decreases as the window size increases (Fig. 3b, (ii)). In contrast, if the transient period is sufficiently long and the unstable dynamics are excluded, the probability of predictability ≤ 0.1 increases with increasing window size, and the required tolerance increases with the window size (Fig. 3b, right).

Based on this property, the transient period was determined as follows. We first identify days on which the required tolerance does not decrease with window size and increases for at least one window size in the heatmap. The first such day is selected as the transient period. If no such transient period is identified within 45 days, it is set to 45 days, as longer transient periods are not appropriate for this analysis (this did not occur in this study). This upper limit is imposed to prevent information leakage from data collected after hibernation onset, which would otherwise be used to determine the transient period. Then, the loosest tolerance at which the LPR was at least 0.01 in the 15-day calibration window was selected as a final tolerance.

### Calculation of HPR and HPR-T

Considering the predictability time series contained substantial noise, we quantified its overall tendency by calculating the high predictability ratio (HPR) using a 5-day moving window (Fig. 3c and Fig. 4a, left). This HPR was defined as

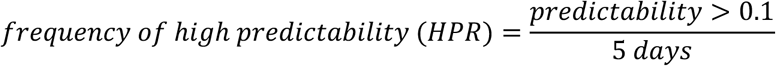

A smaller HPR indicates a higher likelihood that the onset of hibernation is approaching. Importantly, this likelihood has a basal increment; hibernation is induced under SP-cold conditions, and the probability of entering hibernation increases with the duration of exposure to these conditions. To incorporate this effect, we introduced a slowly decreasing linear trend to the HPR (HPR-T), assuming that the likelihood of hibernation onset gradually increases over time (Fig. 4a, right). The slope of the decreasing line was varied from 0 to –0.015 in increments of 0.00075 per day. Hibernation onset was considered to be approaching when the HPR-T fell below the threshold (Fig. 4a, right), which varied from 0.05 to 0.95 in increments of 0.05. The prediction was searched only after the 15-day calibration window (S3 Fig). Among the threshold–slope combinations with the highest success rate in the high-resolution cohort, the one with the smallest absolute slope and the lowest threshold in the largest connected region of the heatmap was selected (threshold 0.75, slope −0.003; star in Fig. 4b).

### Calculation of predictability in low-resolution data

To assess whether the prediction setting generalized to independent data, we applied the best-performing setting obtained from the high-resolution cohort (10-min sampling interval), namely a threshold of 0.75 and a slope of -0.003, to the low-resolution cohort (90-min sampling interval) without further adjustment (Fig. 4c). Because the predictability calculation was developed for data sampled every 10 min, we first linearly interpolated the low-resolution body-temperature data between adjacent measurements to obtain a 10-min sampling interval. We then applied the same procedure as for the high-resolution data to the interpolated data, including the individualized calibration of the transient period and error tolerance, the calculation of HPR-T, and the evaluation of prediction success using the 14-day criterion.

### Comparison with conventional EWS indicators and a time-only baseline

To examine how much predictability contributed to the prediction, we replaced HPR with constant (a time-only baseline) and conventional EWS indicators and repeated the prediction process of HPR-T (Fig. 5). Here, conventional EWS indicators, namely variance, lag-1 autocorrelation, and Smax, were computed following Sugimoto et al. (14). Specifically, at each sampling time, the preceding 20 days of body temperature were detrended by LOWESS (span 1 day). While Sugimoto et al. fitted LOWESS to the whole time series data, we fitted LOWESS within each window so that no data after the current time were used. Then the residual of LOWESS was used to compute the indicators, particularly with Smax defined as the maximum of the Welch power spectrum (40-sample segments, 50% overlap).

Considering that these indicators increase before a transition, unlike decreasing HPR, each indicator *x*(*t*) was converted to a score *S*(*t*) = 1 + *x*(*t*_0_) − *x*(*t*), where *t*₀ is the first available time point, so that the score starts at 1 and decreases as the indicator rises. The score replaced HPR in the HPR-T procedure, with the same trend, the same 399 threshold–slope combinations, and the same 14-day criterion. For the time-only baseline, HPR was replaced by the constant 1, so that HPR-T crosses the threshold θ at a fixed time, (1 − θ)/|*s*| days after the cold start. For each method, the threshold–slope combination was selected in the high-resolution cohort with the same rule as for HPR-T and applied to the low-resolution cohort without modification.

To test whether the predictions relied on being made immediately before hibernation onset, we additionally required a minimum lead time (0 h, 6 h, 1 day, or 2 days), counting a prediction as successful only if it was made at least the minimum lead time before onset and no more than 14 days before onset. For each minimum lead time and each method, we then counted the threshold–slope combinations in which at least 10%, 20%, or 30% of the 23 hamsters (both cohorts combined) were predicted successfully, as a percentage of the 399 combinations (Fig. 5b).

## Data Availability

The high-resolution body-temperature data of Syrian hamsters used in this study correspond to datasets #1110, #1119, #1126, #1130, #1132, #1168, #1170, #1183, #1185, and #1188 reported in Nakagawa and Yamaguchi (2023) (8). The low-resolution data correspond to datasets #1–#13 compiled in Gibo et al. (2024)(9), which were originally reported in Chayama et al. (2016) (7).

## Code Availability

The codes underlying this work are provided as a ZIP file ‘HPR-T.zip’ for the reviewers and will be made publicly available upon acceptance.

## Competing interests

The authors have declared that no competing interests exist.

## Funding

This work was supported by the Institute for Basic Science (grant no. IBS-R029-C3, J.K.K.), Basic Science Research Program through the National Research Foundation of Korea (NRF) funded by the Ministry of Education grant RS-2025-25397599 (J.K.K.), and RS-2023-00245056 (B.C. and D.L.). The funders had no role in study design, data collection and analysis, decision to publish, or preparation of the manuscript.

## Acknowledgments

We thank Yoshifumi Yamaguchi (Hokkaido University) and Satoshi Nakagawa (Hokkaido University) for providing the data and for their helpful discussions, and Gen Kurosawa (RIKEN) for his helpful discussions.

## Author Contributions Statement

Conceptualization: Shingo Gibo, Jae Kyoung Kim

Data curation: Shingo Gibo, Jae Kyoung Kim

Formal analysis: Dongju Lim, Dasom Lee

Funding acquisition: Jae Kyoung Kim

Investigation: Dongju Lim, Dasom Lee, Jae Kyoung Kim

Methodology: Dongju Lim, Dasom Lee, Jae Kyoung Kim

Project administration: Jae Kyoung Kim

Supervision: Jae Kyoung Kim

Validation: Dongju Lim, Dasom Lee, Jae Kyoung Kim

Visualization: Dongju Lim, Dasom Lee

Writing – original draft: Dongju Lim, Dasom Lee, Boseung Choi, Jae Kyoung Kim

Writing – review & editing: Dongju Lim, Dasom Lee, Shingo Gibo, Boseung Choi, Jae Kyoung Kim

## Supporting information

**S1 File. HPR-T.zip.** Computational package for HPR-T

**S1 Fig.**
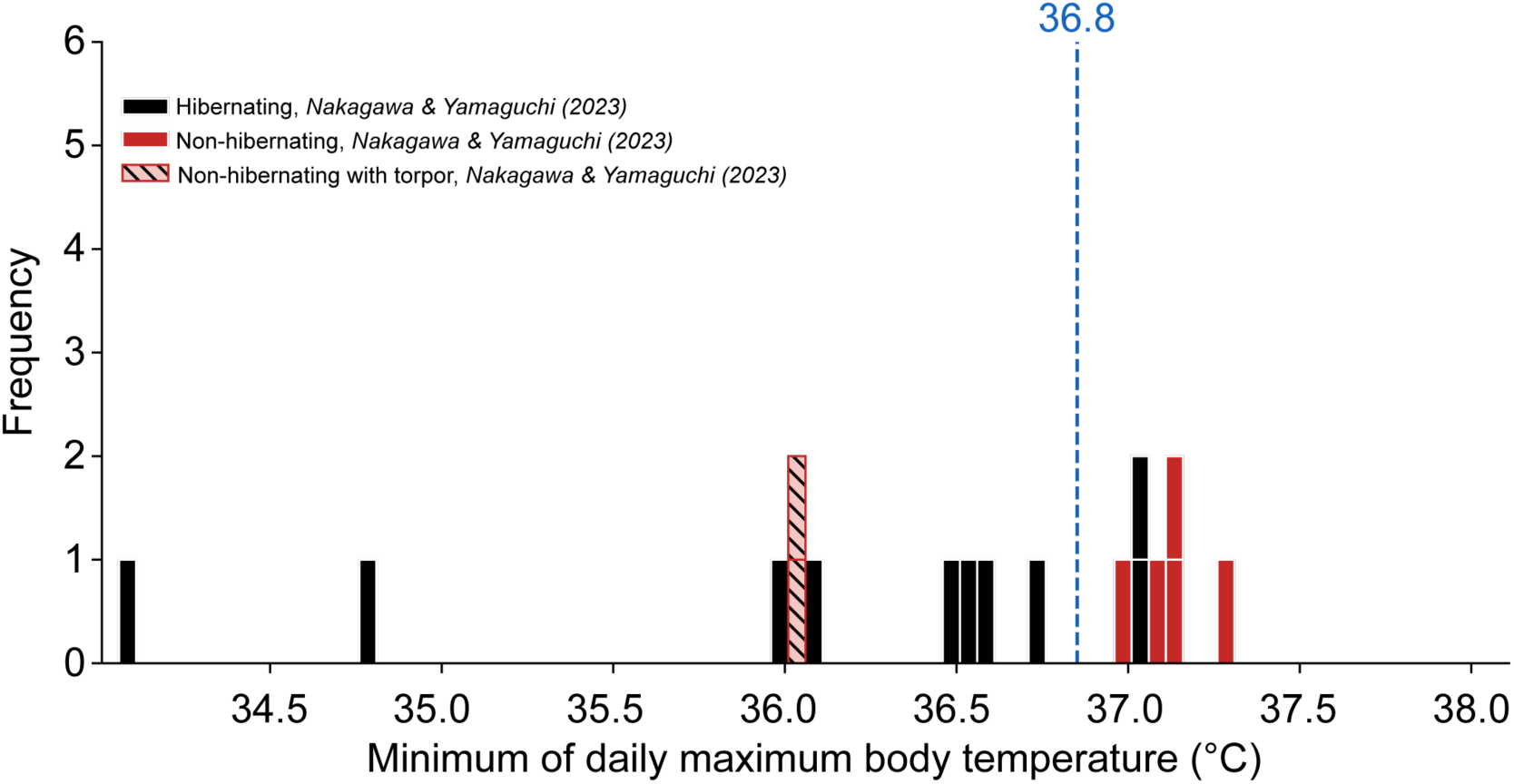
Non-hibernating hamsters tend to maintain a higher daily maximum body temperature than hibernating hamsters. Histogram of the minimum of the 3-day moving average of daily maximum body temperature in hamsters reported by Nakagawa and Yamaguchi (8). Black bars indicate hamsters that entered hibernation (n = 10), and red bars indicate hamsters that did not enter hibernation (n = 7), including two that exhibited torpor without entering hibernation (hatched bars). For hibernating hamsters, the minimum was calculated from the start of SP-cold exposure to hibernation onset; for non-hibernating hamsters, it was calculated from the start of SP-cold exposure to day 100. The blue dashed line indicates a threshold of 36.8 °C. Using this threshold, 13 of 17 hamsters (76%) were correctly classified as hibernating or non-hibernating.

**S2 Fig.**
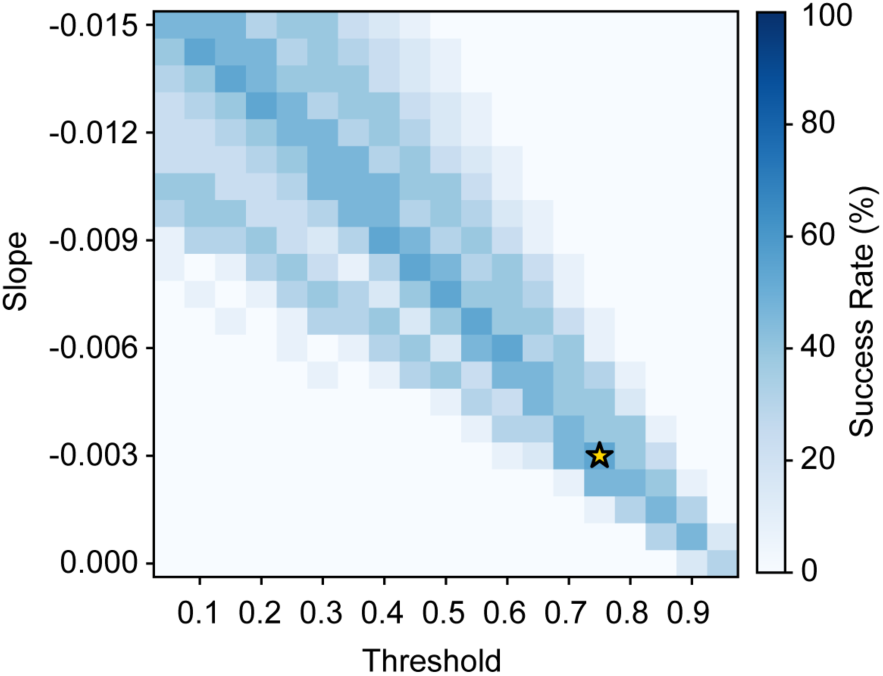
HPR-T outperforms conventional method across a broad range of slope and threshold. Heatmap in Fig. 4b but calculated from low-resolution data, with the star representing the best setting selected from high-resolution data. HPR-T outperforms the conventional temperature-drop method (0% success rate) over a broad range of slopes and thresholds.

**S3 Fig.**
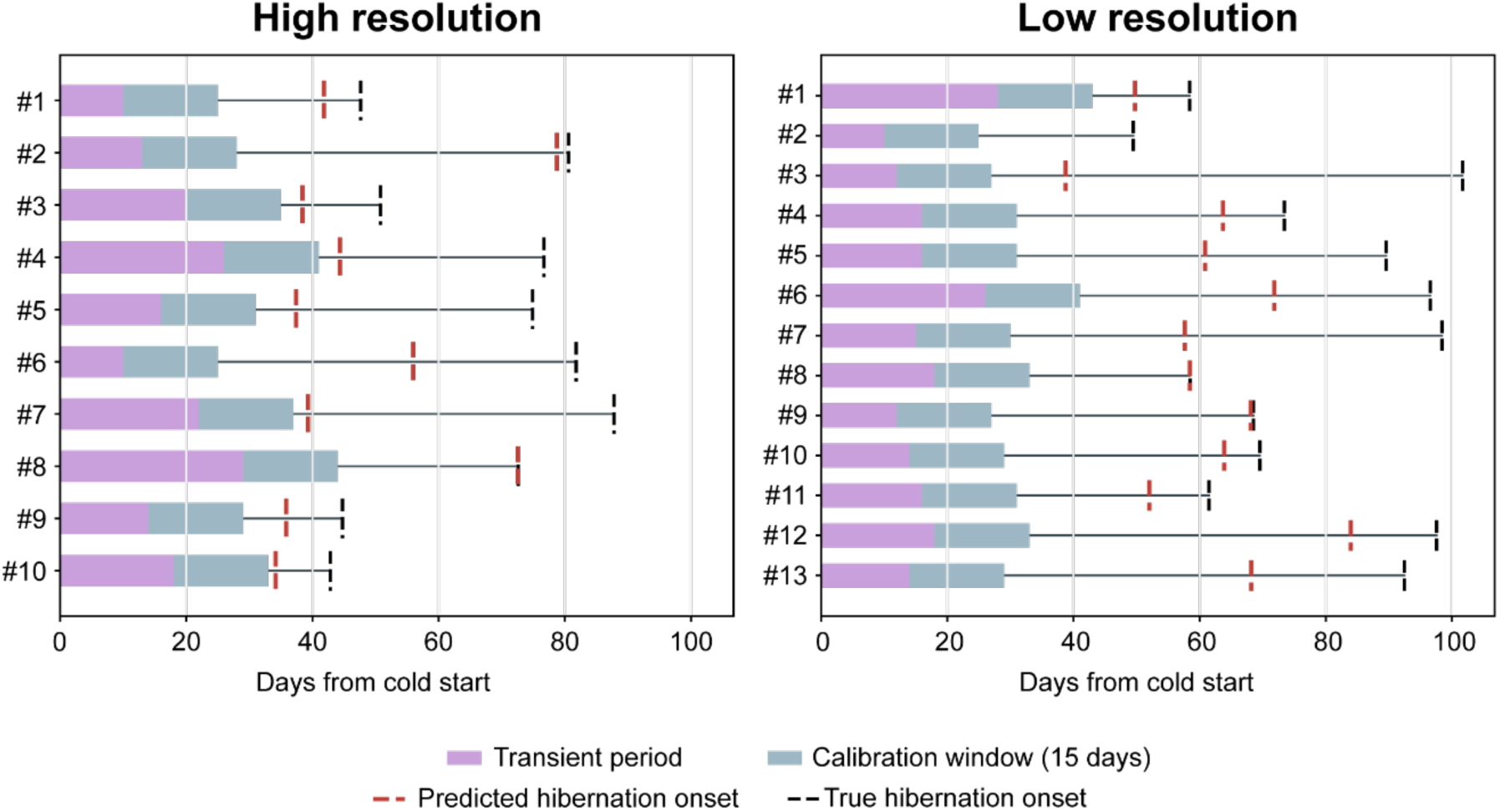
Individualized transient periods relative to the pre-hibernation period. Each bar represents one hamster in the high-resolution (left) and low-resolution (right) cohorts, plotted against the number of days since the onset of SP-cold conditions. Purple segments indicate the individualized transient period, light blue segments indicate the 15-day calibration window, black lines indicate the remaining pre-hibernation period from the end of the transient period to hibernation onset, red lines indicate the hibernation onset predicted from HPR-T, and dashed lines indicate the true hibernation onset. For hamsters in which no candidate transient period satisfied the selection criterion within the search range, the transient period was set to its maximum value, and the remaining pre-hibernation period is shown in pink.

## Notes

### Competing Interest Statement

The authors have declared no competing interest.

